# Train-C: multiplexed and combinatorial profiling of transcription factor-associated chromatin contacts

**DOI:** 10.64898/2026.12.18.775362

**Authors:** Yulong Su, Xiaoying Wu, William Stafford Noble, Robert N. Eisenman

## Abstract

Transcription factors regulate gene expression through interactions with DNA regulatory elements and cofactors within chromatin. Protein-directed chromosome conformation capture typically profiles one target per experiment, limiting analysis of transcription factor networks whose members share genomic targets and interaction partners. Here we describe Train-C (Transcription factor Indexing Capture of chromatin conformation), which uses antibody-conjugated oligonucleotides as both factor-specific indices and bridging linkers for proximity ligation. A single reaction generates factor-resolved contact maps and identifies pairs of factors detected in the same ligation product. In unperturbed K562 cells, Train-C yielded reproducible maps for CTCF, MAX, MYC, and MGA. CTCF contacts agreed with published ChIA-PET data. CTCF loop anchors were enriched for the CTCF motif, whereas MAX, MYC, and MGA anchors shared a canonical E-box motif. Despite extensive regional overlap of MYC and MGA peaks in ChIP-seq, Train-C readily captured each factor with MAX but rarely captured MYC and MGA together. This expected pattern of MAX partnerships supported the specificity of paired capture. Compared with a basic-region mutant (4RA), wild-type MGA suppressed K562 proliferation more strongly and was associated with more MAX-MGA and fewer MYC-MAX loops at the *MYC* locus. Local CTCF contact patterns were similar in both conditions. Train-C combines multiplexed contact mapping with combinatorial factor capture to examine the composition of factor-associated contacts and their responses to perturbation.

## INTRODUCTION

Transcriptional regulation emerges from the coordinated activities of multiple transcription factors (TFs) acting across the genome. Individual regulatory elements may be occupied by multiple TFs, with transcriptional output depending on which factors are present and how their functions are coordinated. These relationships extend into three dimensions, where distal regulatory elements and promoters can be brought into spatial proximity (Lieberman-Aiden et al., 2009). Chromosome conformation capture methods such as Hi-C map these contacts genome-wide, whereas protein-directed approaches, including ChIA-PET (Fullwood et al., 2009; Tang et al., 2015), HiChIP (Mumbach et al., 2016), and PLAC-seq (Fang et al., 2016), enrich contacts associated with a chosen protein. These methods have enabled detailed analysis of chromatin architecture and its associated factors (Grubert et al., 2020), but their conventional implementations profile one target per experiment. Consequently, relationships between factors are generally inferred by overlaying independently generated maps. Such overlap establishes that factors associate with related genomic regions, but cannot distinguish joint capture at a contact from binding at nearby positions or in different cells. This distinction becomes important when a regulatory network uses shared DNA recognition sequences and alternative protein partners.

Antibody-associated oligonucleotide barcoding offers a way to retain several protein identities within one experimental sample. Approaches such as multi-CUT&Tag (Gopalan et al., 2021) and ChIP-DIP (Perez et al., 2024) multiplex chromatin protein profiling, while related strategies couple intranuclear protein measurements to transcriptomes or chromatin accessibility (Chung et al., 2021; Chen et al., 2022). These approaches expand the molecular features that can be measured together, but do not directly connect protein identities to pairs of contacting genomic positions. We reasoned that the oligonucleotide used to index an antibody could also serve as a linker for proximity ligation, preserving factor identity and genomic contact in the same molecular product. Products retaining distinct probe indices could additionally identify factor pairs captured together, extending the information available from separate occupancy maps. We implemented this design as Train-C (Transcription factor Indexing Capture of chromatin conformation), which combines factor-resolved contact mapping with a readout of paired factor identities from a shared chromatin preparation.

The MYC-MAX network provides a biologically informative setting for evaluating this approach. MYC forms sequence-specific DNA-binding heterodimers with MAX (Blackwood and Eisenman, 1991), which also partners with MXD proteins, MNT, and MGA (Ayer et al., 1993; Hurlin et al., 1999; Hurlin and Huang, 2006; Carroll et al., 2018). Alternative MAX-containing complexes recognize related E-box sequences while supporting different transcriptional outputs, linking shared genomic targeting to the balance between growth-promoting and repressive programs (Carroll et al., 2018; Dhanasekaran et al., 2022). MGA combines a MAX-interacting basic helix-loop-helix leucine zipper (bHLHZ) domain with a T-box DNA-binding domain and participates in noncanonical PRC1.6-mediated repression (Hurlin et al., 1999; Mathsyaraja et al., 2021). Similar occupancy profiles therefore need not imply equivalent regulatory complexes or relationships to chromatin contacts. We used Train-C to compare contacts associated with endogenous MYC, MAX, and MGA alongside CTCF in K562 cells. We then examined how increased MGA expression alters these patterns and whether its DNA-recognition region contributes to the contact response and growth suppression.

## RESULTS

### Train-C couples transcription factor identity to proximity ligation

Train-C uses an antibody-conjugated oligonucleotide to couple factor identity to chromatin contact. The oligonucleotide carries a factor-specific index and PCR handles on either side of an internal attachment site, allowing both ends to participate in ligation to genomic DNA (Supplementary Fig. 1a). Each antibody is assigned a distinct index, so the index identifies the targeted factor independently of the genomic sequence to which the linker is joined. Indexed probes are introduced together into crosslinked, fragmented chromatin, and proximity ligation incorporates their linkers into products containing genomic DNA from the surrounding chromatin assembly. Circularization and inverse PCR then generate a library that preserves probe identity alongside the joined genomic sequences (Fig. 1a).

**Figure 1.**
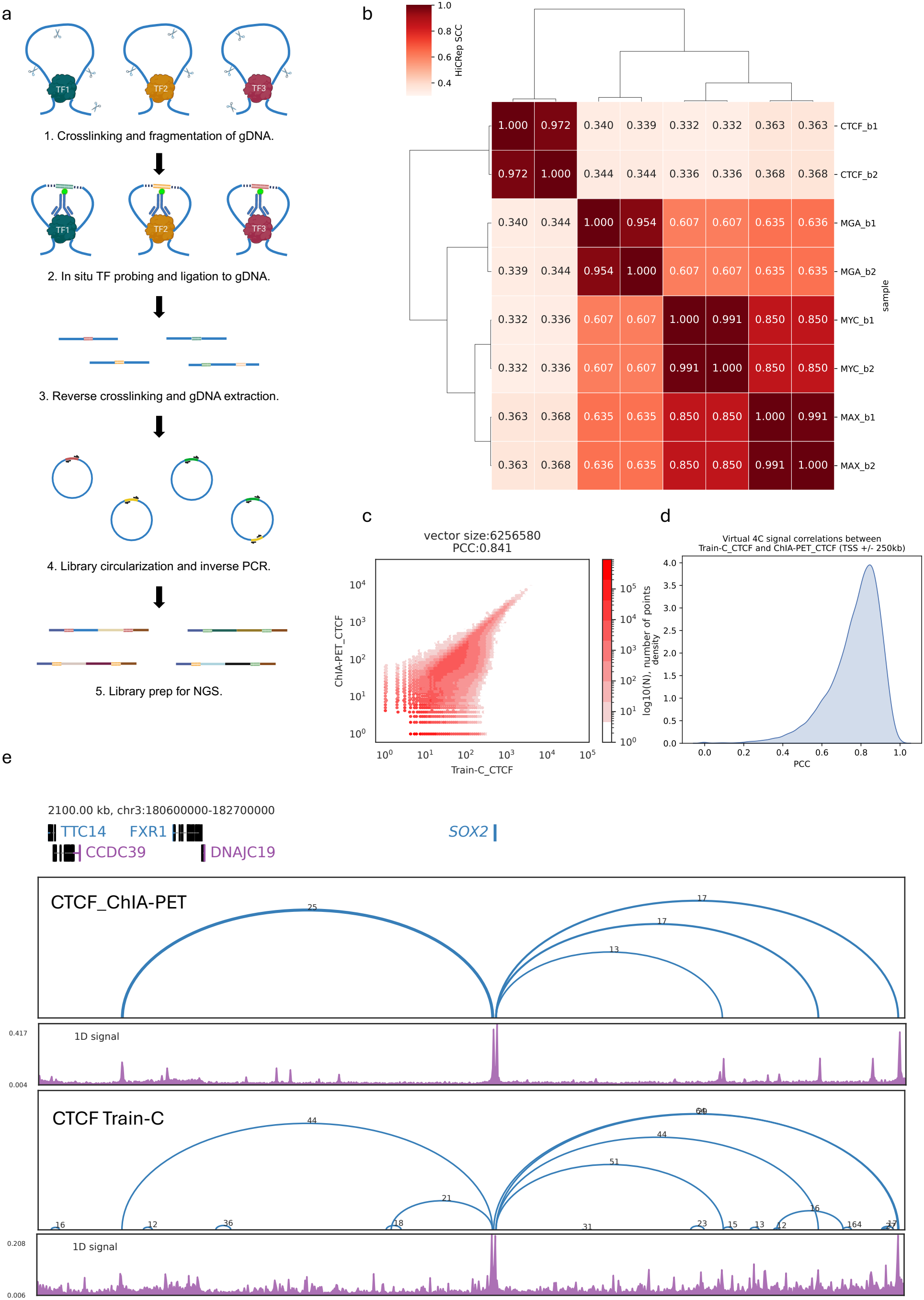
Train-C design and consistency analysis. Train-C data were obtained from endogenous factors in unperturbed K562 cells (steady state). (a) Train-C workflow: crosslinking and in situ fragmentation of genomic DNA; in situ probing with oligonucleotide-conjugated antibodies and ligation to genomic DNA; reverse crosslinking and DNA extraction; circularization and inverse PCR; library preparation. (b) Hierarchically clustered matrix of pairwise HiCRep stratum-adjusted correlation coefficients (SCCs) between contact maps binned at 10 kb, with two biological replicates of each indexed factor. Values are mean chromosome-level SCCs. (c) Density scatter of binned contact frequencies, Train-C CTCF against ENCODE K562 CTCF ChIA-PET; color indicates bins per hexagon (log10). (d) Distribution of per-viewpoint Pearson correlations between Train-C and ChIA-PET virtual 4C profiles, computed at transcription start sites within ±250 kb. (e) Loop calls and one-dimensional signal at the SOX2 locus: gene annotation, ChIA-PET reference, and Train-C CTCF.

The indices separate the resulting products into individual-factor and paired-factor classes (Supplementary Fig. 1b). A product with the same factor index at both sequenced ends contributes to the corresponding individual-factor map; different indices define a paired class, such as MYC-MAX. Thus, four probes provide four individual-factor classes and six possible pairwise combinations from one reaction. The single-factor designation describes the detected indices, rather than asserting that only one protein was present, while a paired product records two probe identities associated with the same ligation product. Together, these readouts provide maps for each targeted factor and identify which pairs are detected jointly within the contact library.

We chose K562 cells because extensive genomic reference data are available and perturbations of *MYC* regulatory elements can affect both *MYC* expression and cell proliferation (Fulco et al., 2016). To identify an alternative MAX partner with a measurable phenotype, we screened a barcoded overexpression library spanning MYC-family proteins, MAX and its alternative partners, related MLX-network factors, and chromatin regulators (Supplementary Fig. 1c; Supplementary Table 1). Changes in barcode abundance over the growth period distinguished constructs that became depleted from those that were maintained or enriched. MGA showed the strongest negative gene-level effect among the displayed entries, with approximately 40-fold lower relative barcode abundance at the endpoint and concordant depletion of the individually labeled MGA constructs (Supplementary Fig. 1d,e). MNT and SIN3A also showed depletion, whereas the aggregate MYC and MAX effects were modestly positive. This comparison identified MGA as a growth-repressive perturbation within the network and motivated its inclusion in the Train-C panel. We profiled endogenous MYC, MAX, and MGA in K562 cells alongside CTCF, whose well-characterized loops provided a benchmark for assessing how faithfully Train-C recovered known contacts in a multiplexed reaction.

We first asked whether each factor yielded a reproducible contact map in the four-probe reaction. At 10-kb resolution, HiCRep stratum-adjusted correlation coefficients (SCCs) between biological replicates are mostly above 0.95 (Fig. 1b). Replicates clustered by factor, with the three MYC network factors grouping separately from CTCF. Among different factors, MYC and MAX showed the highest concordance (SCC = 0.850). To assess how well the multiplexed reaction recovered established CTCF contacts, we compared the Train-C CTCF channel with ENCODE CTCF ChIA-PET data from K562 cells (ENCODE Project Consortium, 2012). Binned contact frequencies were correlated across the genome (Pearson r = 0.841, Fig. 1c). The two assays also yielded similar promoter-centered contact profiles across 250 kb on either side of transcription start sites (Fig. 1d). At the *SOX2* locus, both assays detected a prominent CTCF anchor near the gene and long-range contacts extending in both directions (Fig. 1e). Train-C recovered the nested contacts on one side of the anchor and detected additional shorter contacts within the interval. Thus, the four-probe reaction preserved the location of the major CTCF anchors and the connections between them.

### Single-factor maps reveal distinct contact patterns and sequence preferences

Given the genome-wide similarity of the MYC and MAX maps, we asked which of their contacts were also evident in the MGA map. We examined a 250-kb interval containing *GATA1* and *HDAC6*, two genes whose expression is sensitive to enhancer perturbations in K562 cells (Fulco et al., 2016). MYC and MAX showed coincident peaks around *GATA1* and *HDAC6* and similar patterns of contacts with distal sites across the interval (Fig. 2a). CTCF peaks occupied different positions, and its contact map showed long-range interactions spanning the *GATA1*–*HDAC6* region.

**Figure 2.**
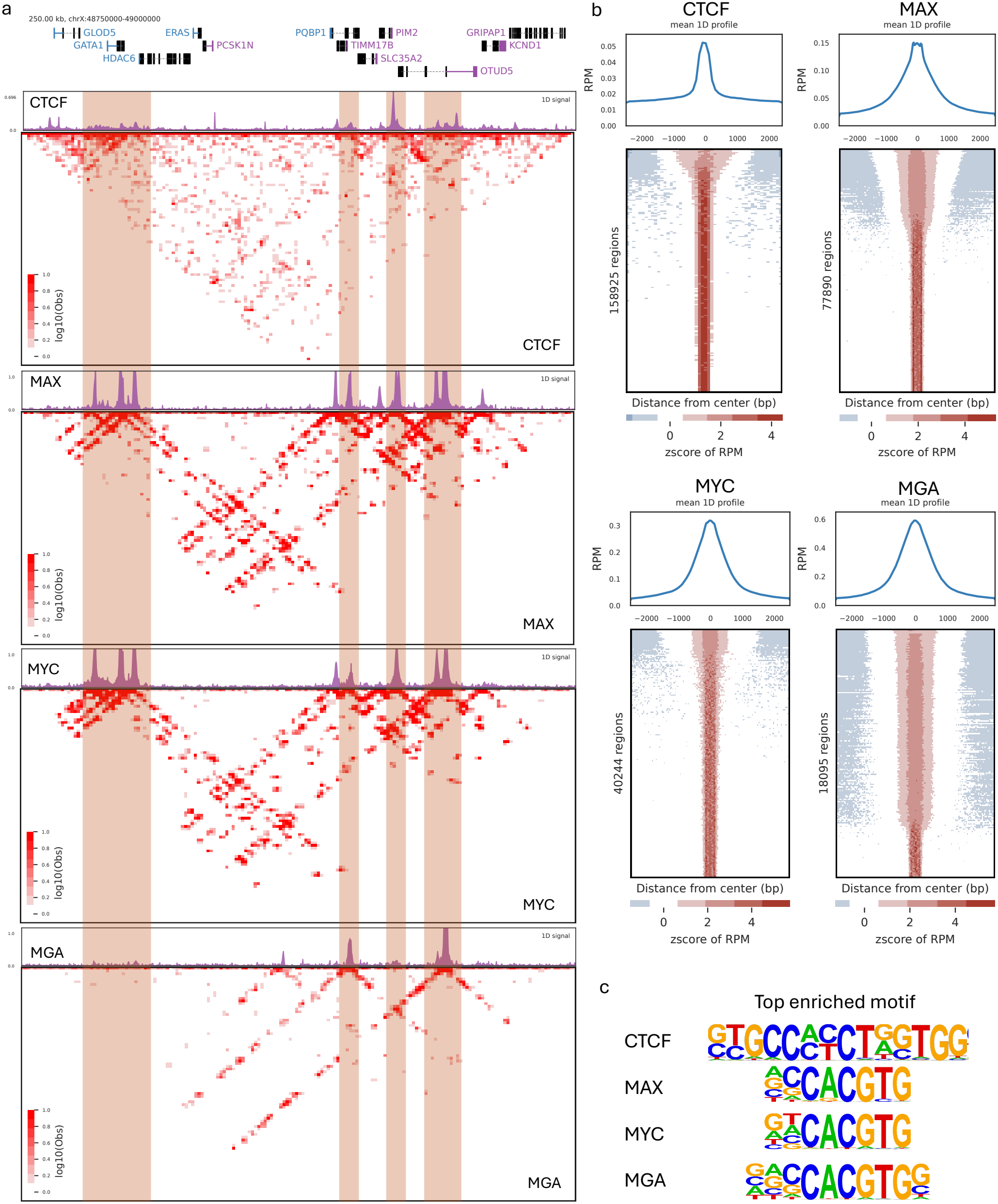
Single-factor profiles and motif enrichment at loop anchors. (a) Gene annotations, one-dimensional Train-C signal (purple), and contact matrices (red) for CTCF, MAX, MYC, and MGA across a 250-kb interval containing GATA1 and HDAC6. Shaded bands mark regions highlighted for comparison across channels. Matrix color indicates log10-transformed observed contact counts. (b) Mean signal in reads per million (RPM, top) and heatmaps of individual regions (z-scores of RPM, bottom) within 2 kb on either side of each peak center. The analysis includes 158,925 CTCF, 77,890 MAX, 40,244 MYC, and 18,095 MGA regions. The vertical scales of the mean profiles differ among channels. (c) Sequence logos of the highest-ranked known HOMER motif at loop anchors in each channel. Supplementary Fig. 2b shows the top three motifs from the same analysis and their enrichment statistics.

MGA shared a subset of the MYC and MAX peaks. Its strongest signals included a site near *TIMM17B* and a distal site beyond *PIM2*. The MGA map showed a prominent contact between these sites, with less signal across the *GATA1*–*HDAC6* region than in the MYC and MAX maps. The distal site lies near a regulatory element previously linked to *PIM2* expression in K562 cells (Fulco et al., 2019).

The four channels yielded different numbers of paired-end tags (PETs), so we examined how sampling depth affected contact recovery (Supplementary Fig. 2a). Contact frequency declined with genomic distance in every channel, and deeper sampling recovered more contact bins supported by at least five PETs. To assess map resolution, we measured the fraction of PETs that shared a bin with at least one other PET. At 1 kb, the finest scale tested, this fraction was 91% for both MAX and MYC. For MGA and CTCF, it first exceeded 80% at 5 kb (87%) and 10 kb (82%), respectively (Supplementary Fig. 2a, right).

To determine whether the four channels also differed in the distribution of local signal, we aligned the one-dimensional profiles at peak centers across the genome (Fig. 2b). All four channels showed central enrichment. The CTCF profile was sharply focused at the peak center, whereas the MAX, MYC, and MGA profiles extended farther into the flanking regions. To test the specificity of the single-factor maps, we used HOMER to rank known motifs at loop anchors in each channel (Fig. 2c and Supplementary Fig. 2b). The CTCF motif ranked first at CTCF anchors, with 10.1-fold enrichment over background. The top motifs for MAX, MYC, and MGA shared the canonical E-box core CACGTG. The c-Myc motif ranked first for MAX and MYC (1.8- and 1.7-fold enrichment, respectively), and the CLOCK motif ranked first for MGA (1.8-fold enrichment). Recovery of the expected CTCF and E-box motifs supported the specificity of the multiplexed readout. Within the network, however, the E-box alone cannot distinguish among alternative MAX heterodimers (Blackwood and Eisenman, 1991; Ayer et al., 1993; Hurlin et al., 1999; James and Eisenman, 2002).

### Paired capture distinguishes alternative MAX partners at shared genomic sites

We asked whether the overlap between individual binding profiles predicted which factors Train-C would capture together. In independent K562 ChIP-seq datasets, 78% of MYC peak summits lay within 2 kb of a MAX summit and 72% within 2 kb of an MGA summit (Supplementary Fig. 3a,b). Such proximity can arise from binding at neighboring sites, in different cells, or at different times. We therefore compared the frequencies of MYC-MAX and MYC-MGA products in the Train-C library.

The physical basis of the paired readout lies in which linkers remain together during secondary digestion and circularization (Fig. 3a). Consider a chromatin contact associated with two targeted factors: if both antibody probes contribute linkers to the same proximity-ligation product, that product can carry both factor indices. After crosslink reversal, restriction digestion cuts genomic DNA while leaving the probe oligonucleotides intact. A fragment containing one linker flanked by genomic DNA can circularize and produce the corresponding individual-factor readout. If two linkers are separated by genomic DNA that remains uncut, for example because it lacks a suitable restriction site or escapes cleavage, both linkers can instead be retained within one circular template. Inverse PCR across this template can generate products with different factor indices at the sequenced ends. Retention of two linkers is therefore an additional requirement for paired detection, helping explain why these products are less abundant than individual-factor products. The paired readout captures a subset of the original ligation products in which information about both targeted factors survives library preparation.

**Figure 3.**
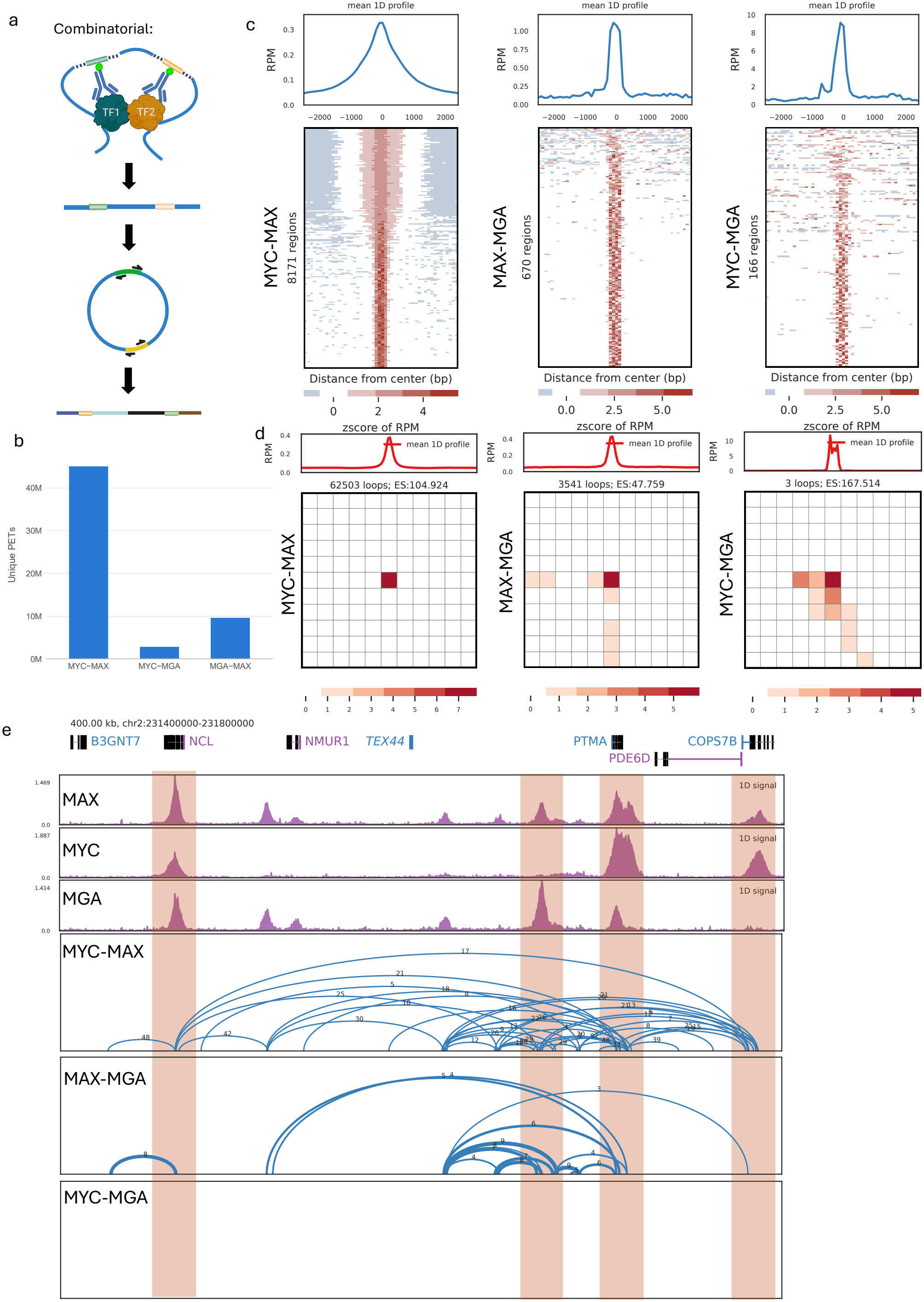
Combinatorial profiling of the MYC–MAX–MGA network. Steady-state K562 cells were profiled as in Figs. 1 and 2. (a) Two indexed probe linkers retained in the same circular template after secondary digestion give rise to an amplified product carrying both factor identities. (b) Unique PETs recovered for each pair. (c) Mean one-dimensional profiles (upper panels) and heatmaps of individual regions (lower panels, z-scores of reads per million) for MYC-MAX (8,171 regions), MAX-MGA (670 regions), and MYC-MGA (166 regions). Axis and color scales vary by panel. (d) Aggregate loop maps for MYC-MAX (62,503 loops, enrichment score [ES] 104.9), MAX-MGA (3,541 loops, ES 47.8), and MYC-MGA (3 loops, ES 167.5). The MYC-MGA score summarizes only three loops. (e) Single-factor profiles for MAX, MYC, and MGA and paired loop calls at the NCL locus. Both MAX-containing pairs yielded loops in this interval, whereas MYC-MGA yielded none.

MYC-MAX yielded the largest number of unique PETs and the most peaks, followed by MAX-MGA and then MYC-MGA (Fig. 3b, 3c). Genome-wide, we called 62,503 MYC-MAX loops and 3,541 MAX-MGA loops, compared with just three MYC-MGA loops (Fig. 3d). The scarcity of MYC-MGA products was expected. MYC requires MAX for sequence-specific binding to canonical E-boxes, and MGA binds these sites in a separate heterodimer with MAX. MYC and MGA do not form a DNA-binding heterodimer with each other (Blackwood and Eisenman, 1991; Hurlin et al., 1999; Llabata et al., 2020). The two established MAX partnerships provided internal positive controls for paired capture. The rarity of MYC-MGA products despite frequent overlap of their ChIP-seq peaks further supported the specificity of Train-C.

The *NCL* region illustrates how these pairwise differences arise around overlapping individual-factor signals. *NCL* encodes nucleolin, a protein involved in ribosome biogenesis, and is a characterized MYC-responsive gene whose response involves intronic E-boxes (Greasley et al., 2000). MYC enrichment at this locus has also been reported in K562 cells (Shao et al., 2017), linking the region to the growth-related transcriptional functions of the network. All three individual-factor channels showed a peak near the *NCL* promoter, with additional overlap at selected distal sites, including the *PTMA* neighborhood (Fig. 3e). Across the displayed interval, MYC-MAX formed a more extensive contact pattern, with about 40 called loops compared with 15 for MAX-MGA. MYC-MAX connections from the *NCL*-proximal anchor extended to both nearby and more distant regions, including the neighborhoods of *PTMA* and *PDE6D-COPS7B*.

MAX-MGA shared a nearby connection with MYC-MAX at the *NCL*-proximal anchor, but its called loops did not include the more distant connections from this anchor toward *PTMA* and the far end of the interval. MAX-MGA contacts were nevertheless present elsewhere in the region, including around *PTMA*, showing that the two classes differed in how shared sites were connected as well as in the number of detected loops. Although all three factors showed promoter-proximal peaks, we detected no MYC-MGA loops in this interval. Paired capture thus distinguished the distal contacts associated with each MAX partner at a locus where their individual peaks overlapped.

### MGA overexpression suppresses K562 growth and alters the MYC-MAX-MGA mediated contact patterns

MGA overexpression reduced K562 fitness in our screen, consistent with its reported roles in repression of MYC-associated programs and PRC1.6-mediated tumor suppression (Llabata et al., 2020; Mathsyaraja et al., 2021). To examine the contribution of its DNA-recognition region, we compared inducible wild-type MGA with a 4RA variant carrying four arginine-to-alanine substitutions in the DNA-contacting basic region of its bHLHZ domain (Supplementary Fig. 4a; Fig. 4a). These substitutions were designed to perturb DNA recognition based on structural studies of related MYC-MAX and MAD-MAX complexes (Nair and Burley, 2003). The two proteins accumulated to similar levels after induction (Supplementary Fig. 4b), yet wild-type MGA suppressed proliferation more strongly. By day 6, the wild-type line contained approximately one-quarter as many cells as the 4RA line (Fig. 4b). This difference implicated the basic region of MGA in growth suppression. We profiled contacts 8 h after induction to ask whether the two forms of MGA also differed in their effects on chromatin contacts.

**Figure 4.**
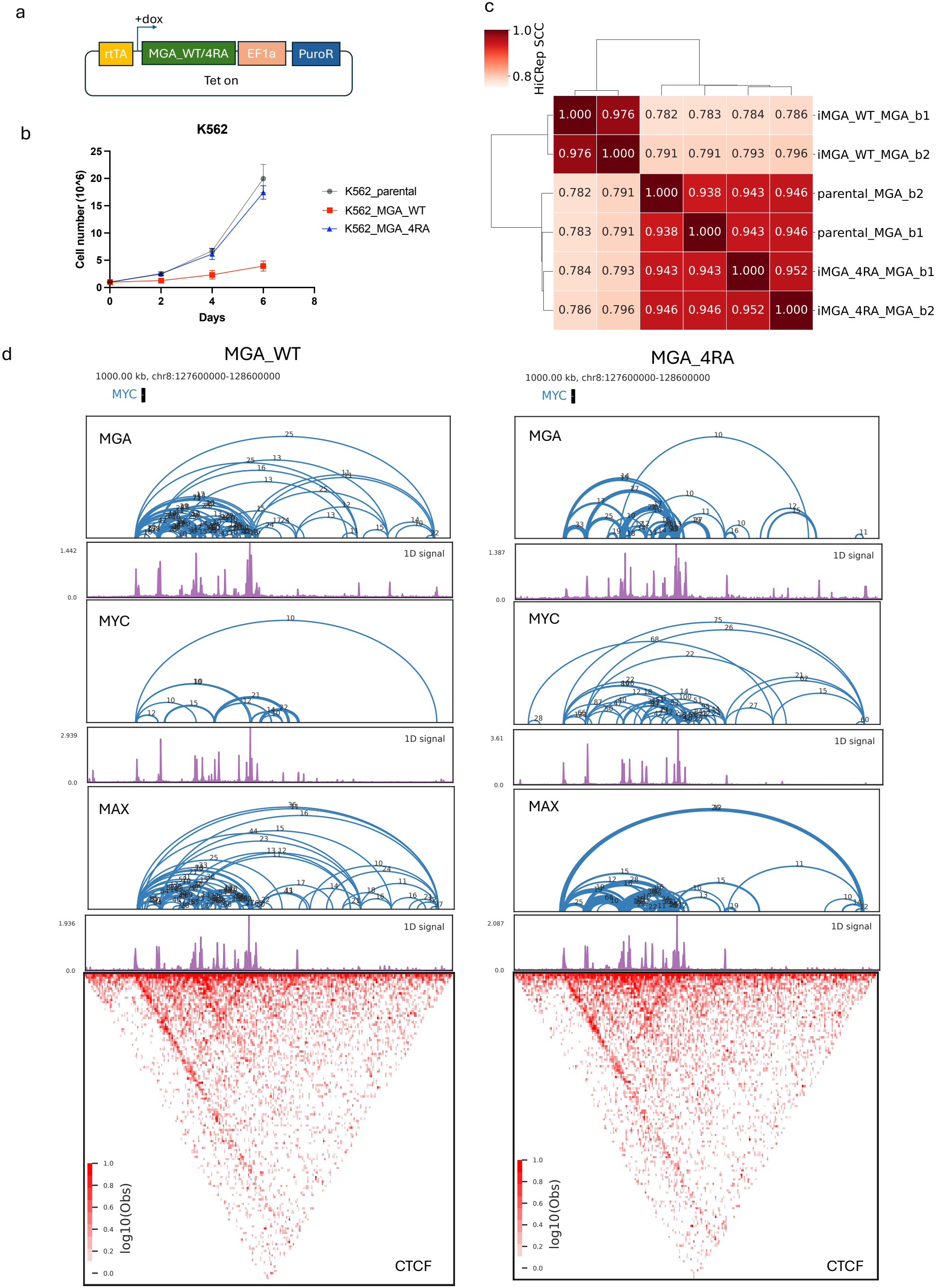
Redistribution of MYC-MAX-MGA mediated chromatin contacts after MGA perturbation. (a) Doxycycline-inducible construct for wild-type or 4RA MGA, comprising rtTA, the dox-responsive MGA cassette, an EF1α promoter, and a puromycin resistance marker. (b) Growth of parental K562 cells and the inducible wild-type and 4RA lines following induction; points show mean cell number, error bars standard deviation. (c) Hierarchically clustered matrix of pairwise HiCRep stratum-adjusted correlation coefficients (SCCs) between MGA-channel contact maps binned at 10 kb, with two biological replicates of each condition: induced wild-type, steady state (unperturbed K562 cells, as characterized in Figs. 1-3), and induced 4RA. Values are mean chromosome-level SCCs. (d) Train-C loop calls and one-dimensional signal at the MYC locus in the induced wild-type (left) and 4RA (right) lines: gene annotation; MGA; MYC; MAX; and the CTCF contact matrix (log10 observed).

We first compared genome-wide MGA contact maps from the two induced lines with those from parental K562 cells expressing endogenous MGA (Fig. 4c). HiCRep stratum-adjusted correlations between 4RA and parental maps (0.943–0.946) were comparable to the correlation between parental replicates (0.938). The wild-type MGA maps clustered separately and showed lower correlations with the parental maps (0.782–0.791). We next examined the *MYC* locus, where enhancer perturbations can alter *MYC* expression and K562 proliferation (Fulco et al., 2016). A nested enhancer network and a promoter-proximal CTCF docking site contribute to *MYC* regulation in this region (Lin et al., 2022; Schuijers et al., 2018). In parental cells, MYC and MAX formed extensive contacts across this interval, whereas MGA contacts were more restricted (Supplementary Fig. 4c). Comparing the two induced lines, we observed more extensive MGA contacts and fewer MYC contacts with wild-type MGA than with 4RA (Fig. 4d). The wild-type map contained about one-quarter as many MYC-associated loops as the 4RA map. Several remaining contacts linked the promoter region to the downstream *PVT1* neighborhood. Their distal anchors lay near regulatory elements associated with alternative *PVT1* transcription start sites that have been shown to influence *MYC* expression and K562 proliferation (Fulco et al., 2016). These connections were also evident in the 4RA maps. MAX-associated contacts persisted in both conditions, with local peaks at several shared sites.

The paired maps revealed a shift in the MAX partner associated with contacts at the *MYC* locus (Supplementary Fig. 4d). Compared with 4RA, the wild-type map contained about one-seventh as many MYC-MAX loops and nearly three times as many MAX-MGA loops. Local CTCF contact patterns remained similar (Fig. 4d). Thus, both the individual-factor and paired maps showed a shift toward MGA-associated contacts in the cells with stronger growth suppression.

## DISCUSSION

Train-C uses an antibody-conjugated oligonucleotide to identify a factor and link contacting DNA fragments in the same reaction. In a four-probe experiment, the CTCF channel recovered contacts seen by ChIA-PET, and the loop anchors of CTCF and the MYC network yielded distinct sequence motifs. Within the MYC network, however, the common E-box preference left the identity of the associated MAX partner unresolved. Retaining two factor indices in one ligation product allowed us to compare the contacts associated with each partnership directly.

The rarity of MYC-MGA products despite extensive regional overlap in ChIP-seq is consistent with MYC and MGA binding E-boxes in separate complexes with MAX (Hurlin et al., 1999; James and Eisenman, 2002; Nair and Burley, 2003). At *NCL*, all three factors showed promoter-proximal peaks, yet only the two established MAX pairs yielded loops. The MYC-MAX and MAX-MGA maps shared a local connection but differed in the distal sites linked to the promoter. Thus, paired capture can distinguish contacts associated with alternative partners even where their binding profiles overlap. A paired product alone cannot establish direct protein binding because the two factors may occupy opposite anchors of a contact.

Wild-type MGA suppressed K562 proliferation more strongly than 4RA despite comparable induction of the two proteins. Only wild-type MGA substantially altered the genome-wide MGA contact pattern relative to parental cells, implicating the basic region of the bHLHZ domain in both responses. At the *MYC* locus, wild-type MGA induction was associated with more extensive MAX-MGA and reduced MYC-MAX contacts. These reciprocal changes are consistent with competition for MAX, for shared E-box sites, or for both.

Cofactor-mediated repression could also contribute to this shift. In lung cancer models, loss of MGA destabilized PRC1.6 components and impaired their chromatin occupancy with little overall change in MYC or MAX occupancy. Deleting the region of MGA containing DUF4801 weakened its association with L3MBTL2 and impaired growth suppression (Mathsyaraja et al., 2021). In K562 cells, recruitment of PRC1.6 to the *MYC* locus could reduce *MYC* transcription and thereby limit the MYC protein available to bind MAX. Comparing *MYC* transcript and protein levels after induction of wild-type MGA and 4RA would help determine whether reduced MYC abundance contributes to the reduction in MYC-MAX contacts.

The paired readout also suggests a route for further methodological development. Changing the secondary restriction enzymes could alter which genomic segments between probe linkers remain intact, potentially extending the paired contacts accessible to Train-C. Such a change would need to preserve the probe sequence and produce templates compatible with circularization and amplification. Comparing complementary enzyme choices could test how strongly paired detection depends on restriction-site placement and fragment length; broader coverage or higher yield would need to be established experimentally.

The simultaneous CTCF readout provides a structural frame of reference for interpreting changes in regulatory factor-associated contacts within the local chromatin architecture. Enhancer perturbation studies in K562 cells have linked *MYC* regulation to chromatin contacts and proliferation (Fulco et al., 2016; Lin et al., 2022). Train-C provides a means to examine which combinations of transcription factors are associated with these contacts. Extending the panel to include MXD family members or MNT, or applying Train-C to the parallel MLX network, could reveal how alternative transcription factor partnerships influence chromatin organization. We anticipate that Train-C, by enabling multiplexed mapping of transcription factor occupancy and factor-specific chromatin interactions, will facilitate mechanistic studies of how transcription factor partnerships shape gene regulatory networks.

## FIGURE LEGENDS

**Supplementary Figure 1. Train-C probe design, read classes, and MYC network overexpression screen**. (a) Probe design: the antibody is conjugated to a double-stranded oligonucleotide carrying a factor-specific index and a PCR handle on either side of the conjugation site, terminating in single-base 3’ overhangs that anneal to A-tailed chromatin ends. Inverse PCR primes from the handles, so amplification reads through the index before reaching genomic sequence. (b) Resolvable read classes for a panel of n probes, comprising n single-factor classes and every two-factor combination. (c) Barcoded lentiviral ORF screen spanning the MYC network, performed in K562 cells in triplicate from day 0 to day 16. Construct annotations, insert and ORF sequences, and barcodes are provided in Supplementary Table 1. (d) Volcano plot of barcode log2 fold change against significance for individual constructs. (e) Mean effect with standard error, ranked by gene or control construct; MYCT58A denotes the engineered MYC T58A variant and is shown separately from wild-type MYC.

**Supplementary Figure 2. Contact map quality and known-motif enrichment at loop anchors**. (a) Rows show the K562 CTCF ChIA-PET reference followed by the Train-C CTCF, MAX, MYC, and MGA channels. Left, observed contact frequency (red), expected frequency after shuffling paired-end tag (PET) ends (blue), and log2 ratio of observed to expected frequencies (green, right axis) as a function of genomic distance. Middle, fraction of contact matrix bins with at least five PETs in the full dataset recovered at each subsampling depth. Right, cumulative percentage of PETs plotted against the cumulative percentage of occupied bins, ordered by increasing PET count. Dashed segments represent bins containing one PET and solid segments represent bins containing two or more PETs. The legends give the percentages of bins and PETs in the latter group. The black diagonal indicates the random expectation. The middle and right columns show bin sizes of 1, 5, 10, and 25 kb. (b) The three highest-ranked known HOMER motifs at loop anchors for each factor, with sequence logos, fold enrichment over background, percentages of target and background sequences containing each motif, P values, and database matches. The first-ranked motif in each group is also shown in Fig. 2c.

**Supplementary Figure 3. Regional proximity of MYC, MAX, and MGA ChIP-seq peaks in K562 cells**. (a) UpSet plot of union sites defined using a summit-distance cutoff of less than 2,000 bp. Bars show intersection sizes and numbers of sites associated with each factor. (b) Percentage of peaks for each reference factor with a partner peak at summit-distance cutoffs of 500, 1,000, 2,000, and 5,000 bp. These statistics describe regional proximity between independently generated peak sets, rather than simultaneous occupancy or complex composition.

**Supplementary Figure 4. MGA alterations, inducible expression, and contact maps at the MYC locus**. (a) Somatic MGA alterations curated across cancers and mapped onto the MGA protein (3,065 aa), showing the distribution of deletions, truncating mutations, and missense substitutions, including the basic-region arginine cluster targeted by the 4RA allele. Domains are marked on the protein bar: green, T-box (residues 77-260); red, bHLHZ (residues 2,423-2,474); blue, DUF4801 (residues 1,043-1,084), within the region implicated in PRC1.6 association (Mathsyaraja et al., 2021). (b) Immunoblot for MGA and γ-tubulin in the inducible wild-type and 4RA lines with and without doxycycline; the arrowhead indicates the 235-kDa molecular weight marker. (c) Parental K562 cells. From top to bottom, gene annotation, loop calls and one-dimensional signal for MGA, MYC, and MAX, and the CTCF contact matrix. (d) Paired Train-C maps for MYC-MAX (top) and MAX-MGA (bottom) following induction of wild-type MGA (left) or 4RA (right). Loop calls appear above each contact matrix. Matrices in (c) and (d) show log10-transformed observed contact counts.

**Supplementary Table 1. Constructs and barcodes for the MYC-network ORF screen**

The accompanying Excel workbook provides RefSeq gene names, RefSeq and Gencode identifiers, isoform or construct identifiers, full insert sequences, ORF sequences, and barcode sequences for the 33 barcoded constructs. MYCT58A contains the MYC-1 sequence with the T58A substitution and a reassigned barcode; its reference identifiers describe the parental MYC sequence. The table notes document the mutation numbering and barcode assignment.

**Supplementary Table 2. ENCODE ChIP-seq and ChIA-PET datasets for K562 cells**

The accompanying Excel workbook lists the ENCODE experiment and file accessions for each dataset. For each factor (CTCF, MYC, MAX, or MGA), one BED file contains ChIP-seq peaks derived from two biological replicates. The four CTCF ChIA-PET FASTQ files form two pairs, one per biological replicate.

## METHODS

### Cell culture

K562 cells were maintained in RPMI-1640 supplemented with 10% fetal bovine serum, 2 mM L-glutamine, and penicillin/streptomycin at 37 °C in 5% CO2. Train-C characterization in Figs. 1-3 used unperturbed K562 cells expressing the targeted factors endogenously; these steady-state samples provide the parental reference in Fig. 4c and Supplementary Fig. 4c.

### Probe design and conjugation

Antibodies against CTCF, MYC, MAX, and MGA were conjugated to double-stranded oligonucleotides in which factor-specific indices and PCR handles flank the conjugation site on either side, terminating in single-base 3’ overhangs that anneal to A-tailed chromatin ends. The four indices were GTAT (CTCF), TTGA (MYC), CCAA (MAX), and GATA (MGA). Each assigned product records at most two factor identities. A panel of n probes therefore defines n single-factor classes and n(n - 1)/2 unordered two-factor classes; the four-probe panel used here yields ten classes. Because inverse PCR primes from the probe-borne handles, amplification extends through the index before reaching ligated genomic sequence, and index identity was recovered from more than 95% of reads.

### Train-C library preparation

The procedure below describes one Train-C reaction; typically, one to three reactions were combined per batch.

10 million K562 cells were fixed in 10 ml of 1% formaldehyde for 10 min at room temperature. Fixation was quenched with 1 ml of 2.5 M glycine for 10 min at room temperature. Cells were then crosslinked in 10 ml of 2 mM ethylene glycol bis(succinimidyl succinate) in PBS for 40 min and quenched as above. Cells were lysed in lysis and permeabilization buffer for 15 min at 4 °C, and nuclei were washed once in the same buffer.

Nuclei were resuspended in 0.5% SDS, incubated at 62 °C for 10 min, and SDS was quenched with Triton X-100. Chromatin was digested in situ with 6 U DNase I for 5 min at room temperature in DNase I buffer supplemented with MnCl2 and RNase A, and the reaction was stopped with EDTA/SDS. Digested ends were blunted with Klenow DNA polymerase and dNTPs for 1 h at 37 °C and A-tailed with Klenow fragment (3’-5’ exo-) and dATP for 1 h at 37 °C, both in Train-C base buffer (0.1% SDS, 0.5% Triton X-100). Aliquots were retained after chromatin preparation and after digestion to monitor chromatin integrity and digestion efficiency.

Probes, 1 µg per target, were combined in a single binding reaction containing Train-C base buffer, DPBS, and fetal bovine serum, and incubated with nuclei for 1 to 3 h at 4 °C followed by 30 min at room temperature. Unbound probe was removed by one to three washes in Train-C base buffer, the number determined per antibody in pilot experiments. Proximity ligation was carried out in situ with T4 DNA ligase for 4 h at room temperature or overnight at 16 °C.

Crosslinks were reversed with proteinase K at 65 °C for 2 h, and DNA was purified on silica columns, fragmented with MseI and BfaI for 30 min at 37 °C, heat inactivated, and circularized with T4 DNA ligase under dilute conditions for 4 h at room temperature or overnight at 16 °C. Residual linear DNA was removed with exonuclease V, and circularized products were column purified. Libraries were generated from 250 to 500 ng of circularized DNA by inverse PCR with a high-fidelity master mix, using the minimum cycle number yielding 50 to 500 ng of product (12 to 16 cycles), size-selected with AMPure XP beads, and assessed by capillary electrophoresis; libraries centered near 350 bp were pooled for sequencing. Buffer compositions, volumes, and the complete protocol are provided as Supplementary Protocol 1.

### Sequencing and read processing

Libraries were sequenced as paired-end reads. Reads were demultiplexed on probe index with cutadapt v4.9 (Martin, 2011), searching both mates independently for 5’-anchored index sequences supplied as a FASTA file and writing each read pair to a file named for the combination of indices found on the two mates. Because the indices are 4 nt, the fractional error tolerance used (-e 0.15) corresponds to zero permitted mismatches, so assignment required an exact index match; insertions and deletions were disallowed (--no-indels). The four indices differ from one another at three of four positions, so converting one index into another would require three coincident sequencing errors. Read pairs carrying the same index on both mates were assigned to the corresponding single-factor channel, and pairs carrying two different indices to the corresponding two-factor class. Demultiplexed reads were processed with tracPre.py, the preprocessing script distributed with cLoops2 (Cao et al., 2022), for alignment to hg38, mapping-quality filtering, duplicate removal, and conversion to BEDPE format. Alignments with MAPQ below 10 were discarded. The retained paired-end tags (PETs) were used for downstream contact analyses. Demultiplexing and contact preprocessing used the published tools cited here; the accompanying SLURM workflows, parameter files, and helper scripts for preparing motif-analysis inputs will be released with the data.

### Contact data processing, peak and loop calling

BEDPE files were processed with cLoops2 (Cao et al., 2022), used for all contact-level analyses unless stated otherwise. We obtained library statistics with qc and compared observed contact frequencies with those expected after shuffling PET ends using estDis at 5 kb. We ran estRes and estSat at bin sizes of 1, 5, 10, and 25 kb. To summarize the estRes curves, we report the smallest tested bin size at which at least 80% of PETs fell in contact matrix bins containing two or more PETs. The estSat curves show the recovery of bins supported by at least five PETs as a function of sampling depth. Peaks were called with cLoops2 callPeaks from short-range PETs within each channel (eps 250, minPts 15, maximum PET distance 200 bp), an approach analogous to standard ChIP-seq peak calling and used here as a measure of anchor signal-to-noise rather than as a substitute for occupancy mapping.

Loops were called with cLoops2 callLoops, which applies density-based clustering (blockDBSCAN) to PET coordinates and tests candidate clusters against a local background. Calling used eps 2000 and minPts 10, with PETs restricted to separations between 1 kb and 3 Mb; the -max_cut option was included in the calling command. Loops were called per chromosome and merged, independently for each single-factor channel, two-factor class, biological replicate, and experimental condition. Identical calling parameters were used throughout, including for the published ChIA-PET reference processed from raw reads through the same pipeline. This standardized the calling procedure but did not normalize differences in sequencing depth or recovery among channels and conditions; comparisons of the displayed call counts are descriptive, as detailed below.

### Aggregation, comparison, and visualization

We used cLoops2 agg to align the one-dimensional signal within 2 kb of peak centers (Figs. 2b and 3c). Mean profiles are shown in reads per million (RPM) and individual regions as heatmaps of RPM z-scores. For paired-factor loops (Fig. 3d), we centered the aggregate contact matrices on the called loops. The enrichment score is the mean ratio of PETs within loops to PETs in surrounding regions.

Similarity among the indexed-factor maps (Fig. 1b) and among the MGA-channel maps from steady-state cells and the two induced lines (Fig. 4c) was assessed using the HiCRep stratum-adjusted correlation coefficient (SCC; Yang et al., 2017). PETs were exported with cLoops2 dump, represented by the midpoints of their paired BEDPE ends, and binned at 10 kb using Cooler (Abdennur and Mirny, 2020).

Cis-contact matrices for hg38 chromosomes 1-22 and X were compared using the Python implementation of HiCRep (Lin et al., 2021), with smoothing half-window h = 1 (a 3 × 3 mean filter) and a maximum genomic distance of 500 kb (dBPMax = 500000). Input counts were normalized by each sample’s total contact count within HiCRep, without downsampling. HiCRep combines correlations within genomic-distance strata to account for the distance dependence of contact frequencies. The score for each sample pair was the unweighted mean of the chromosome-level SCCs, and the resulting similarity matrices were displayed with hierarchical clustering.

For the CTCF comparison (Fig. 1c), matrices were extracted at matched resolution and Pearson correlations calculated from binned frequencies across all bins supported in either dataset. Virtual 4C profiles, which report the interaction distribution anchored at a fixed viewpoint, were extracted at transcription start sites and compared using Pearson correlation within ±250 kb (Fig. 1d). Browser views were generated with cLoops2 plot, with contact matrices displayed as observed counts on a log10 scale.

We examined four genomic intervals in hg38. At *GATA1* (chrX:48,750,000–49,000,000, Fig. 2a), we compared signal tracks and contact matrices across channels. We estimated the positions of peaks and contacts from the genomic axis and compared them with gene annotations and a regulatory element near *PIM2* (chrX:48,940,129–48,941,279, NCBI Gene 119407411, Fulco et al., 2019). At *SOX2* (chr3:180,600,000–182,700,000, Fig. 1e), *NCL* (chr2:231,400,000–231,800,000, Fig. 3e), and *MYC* (chr8:127,600,000–128,600,000, Fig. 4d and Supplementary Fig. 4c,d), we examined the displayed loop arcs. We counted each arc once, irrespective of its numeric label. We calculated ratios of loop counts in the wild-type and 4RA lines at *MYC* from Fig. 4d for single factors and Supplementary Fig. 4d for paired factors. We compared distal anchor positions with the e3 and e4 elements characterized by Fulco et al. (2016). These descriptive comparisons used the original loop calls and thresholds.

### Motif analysis

We analyzed loop anchor sequences from each single-factor channel with HOMER findMotifsGenome.pl (Heinz et al., 2010) using the hg38 reference genome. We performed both de novo and known-motif searches. We used the ranking from the known-motif search to display the top motif for each channel in Fig. 2c and the top three motifs in Supplementary Fig. 2b. Fold enrichment is the fraction of target sequences containing the motif divided by the corresponding fraction of background sequences. We interpreted motif ranks within each channel because the number of input anchors differed across channels.

### ORF overexpression screen

A barcoded lentiviral ORF library spanning the MYC network, with each ORF expressed from an EF1α promoter and linked to a unique barcode, was transduced into K562 cells in triplicate at low multiplicity. The library comprised 33 barcoded constructs, including GFP and MYCT58A controls (Supplementary Table 1). Supplementary Table 1 provides construct identifiers, insert and ORF sequences, and the corresponding barcodes. MYCT58A was based on the MYC-1 ORF with the conventional T58A substitution (ACC to GCC) and used the barcode assigned to TFORF0069 in the source library; the donor’s CSDE1 insert was not used. The listed MYCT58A sequence retains the 45-nucleotide upstream extension present in the MYC-1 record, placing the substituted codon at position 73 of the listed ORF and position 58 from the downstream ATG. Barcode abundance was measured by sequencing at day 0 and day 16, and effects were expressed as log2 fold changes between time points. Supplementary Fig. 1d shows individual construct effects, whereas Supplementary Fig. 1e summarizes mean effects by gene or control construct with standard error, reporting MYCT58A separately from wild-type MYC. Approximate fold changes described in the Results were calculated as 2 raised to the plotted log2 fold change; these quantify changes in relative barcode representation, not absolute cell numbers.

### Inducible MGA lines, growth assays, and immunoblotting

Coding sequences for wild-type MGA and a variant in which four arginine residues within the basic region of the bHLHZ domain were substituted with alanine were cloned into a doxycycline-inducible lentiviral vector carrying rtTA and a puromycin resistance cassette. K562 cells were transduced and selected with puromycin to generate inducible lines. Expression was induced with doxycycline for 8 h prior to Train-C library preparation and for the duration of phenotypic assays. For growth assays, induced cells were seeded alongside parental K562 cells and counted every two days over six days. For immunoblotting, whole-cell lysates from induced and uninduced cells were resolved by SDS-PAGE and probed for MGA, with γ-tubulin as a loading control.

### MGA alteration analysis

Somatic MGA alterations were curated from cBioPortal cancer studies and mapped onto the MGA protein with T-box and bHLHZ domain annotations. The engineered 4RA allele targets four arginine residues in the bHLHZ basic region. Its effects on DNA binding were not measured directly in this study.

### Public datasets

We obtained K562 ChIP-seq peak sets for CTCF, MYC, MAX, and MGA from ENCODE (ENCODE Project Consortium, 2012). For CTCF, we used the ENCODE4 ChIP-seq peak set for GRCh38. To benchmark Train-C, we reprocessed raw paired-end reads from the ENCODE CTCF ChIA-PET experiment in K562 cells. Supplementary Table 2 lists the experiment and file accessions.

### Statistics and reproducibility

Train-C experiments were performed in two biological replicates per target and condition. Map concordance was summarized using HiCRep SCC for both the indexed-factor comparison (Fig. 1b) and the MGA induction comparison (Fig. 4c). Growth assays were performed in independent experiments, with error bars indicating standard deviation.

## Supporting information

Supplementary Protocol 1

## Data availability

Raw and processed Train-C sequencing data will be deposited in the Gene Expression Omnibus prior to publication. Processing and analysis workflows will be made publicly available with the sequencing data, including the demultiplexing configuration and index sequences, SLURM submission scripts, software versions and parameter settings for the cLoops2 and HiCRep analyses, and helper scripts used for chromosome-level SCC aggregation and to derive loop anchors for motif analysis.

## ACKNOWLEDGMENTS

We thank Brian Freie, Patrick Carroll, and Xueqiu Lin for helpful discussions. We also thank Fred Hutchinson Cancer Center’s Shared Resources, particularly the Genomics & Bioinformatics Shared Resource (RRID:SCR_022606), for technical support.

## FUNDING

The National Cancer Institute of the National Institutes of Health supported this work through grants R35CA231989 and R01CA312340 to Robert N. Eisenman. The Genomics & Bioinformatics Shared Resource received support through Cancer Center Support Grant P30CA015704 to the Fred Hutch/University of Washington/Seattle Children’s Cancer Consortium. The content is solely the responsibility of the authors and does not necessarily represent the official views of the National Institutes of Health.

## COMPETING INTERESTS

Y.S. is the sole inventor named on a provisional patent application filed for Train-C.

## Notes

### Competing Interest Statement

Y.S. is the sole inventor named on a provisional patent application filed for Train-C. National Cancer Institute support is detailed in the funding statement. The authors report no other relevant third-party payments or services to themselves or their institutions in the past 36 months.

## REFERENCES

Abdennur, N., and Mirny, L.A. (2020). Cooler: scalable storage for Hi-C data and other genomically labeled arrays. Bioinformatics 36, 311–316.

Ayer, D.E., Kretzner, L., and Eisenman, R.N. (1993). Mad: a heterodimeric partner for Max that antagonizes Myc transcriptional activity. Cell 72, 211–222.

Blackwood, E.M., and Eisenman, R.N. (1991). Max: a helix-loop-helix zipper protein that forms a sequence-specific DNA-binding complex with Myc. Science 251, 1211–1217.

Cao, Y., Liu, S., Ren, G., Tang, Q., and Zhao, K. (2022). cLoops2: a full-stack comprehensive analytical tool for chromatin interactions. Nucleic Acids Res. 50, 57–71.

Carroll, P.A., Freie, B.W., Mathsyaraja, H., and Eisenman, R.N. (2018). The MYC transcription factor network: balancing metabolism, proliferation and oncogenesis. Front. Med. 12, 412–425.

Chen, A.F., Parks, B., Kathiria, A.S., Ober-Reynolds, B., Goronzy, J.J., and Greenleaf, W.J. (2022). NEAT-seq: simultaneous profiling of intra-nuclear proteins, chromatin accessibility and gene expression in single cells. Nat. Methods 19, 547–553.

Chung, H., Parkhurst, C.N., Magee, E.M., Phillips, D., Habibi, E., Chen, F., Yeung, B.Z., Waldman, J., Artis, D., and Regev, A. (2021). Joint single-cell measurements of nuclear proteins and RNA in vivo. Nat. Methods 18, 1204–1212.

Dhanasekaran, R., Deutzmann, A., Mahauad-Fernandez, W.D., Hansen, A.S., Gouw, A.M., and Felsher, D.W. (2022). The MYC oncogene—the grand orchestrator of cancer growth and immune evasion. Nat. Rev. Clin. Oncol. 19, 23–36.

ENCODE Project Consortium (2012). An integrated encyclopedia of DNA elements in the human genome. Nature 489, 57–74.

Fang, R., Yu, M., Li, G., Chee, S., Liu, T., Schmitt, A.D., and Ren, B. (2016). Mapping of long-range chromatin interactions by proximity ligation-assisted ChIP-seq. Cell Res. 26, 1345–1348.

Fulco, C.P., Munschauer, M., Anyoha, R., Munson, G., Grossman, S.R., Perez, E.M., Kane, M., Cleary, B., Lander, E.S., and Engreitz, J.M. (2016). Systematic mapping of functional enhancer-promoter connections with CRISPR interference. Science 354, 769–773.

Fulco, C.P., Nasser, J., Jones, T.R., Munson, G., Bergman, D.T., Subramanian, V., Grossman, S.R., Anyoha, R., Doughty, B.R., Patwardhan, T.A., Nguyen, T.H., Kane, M., Perez, E.M., Durand, N.C., Lareau, C.A., Stamenova, E.K., Aiden, E.L., Lander, E.S., and Engreitz, J.M. (2019). Activity-by-contact model of enhancer-promoter regulation from thousands of CRISPR perturbations. Nat. Genet. 51, 1664–1669.

Fullwood, M.J., Liu, M.H., Pan, Y.F., Liu, J., Xu, H., Mohamed, Y.B., Orlov, Y.L., Velkov, S., Ho, A., Mei, P.H., et al. (2009). An oestrogen-receptor-α-bound human chromatin interactome. Nature 462, 58–64.

Gopalan, S., Wang, Y., Harper, N.W., Garber, M., and Fazzio, T.G. (2021). Simultaneous profiling of multiple chromatin proteins in the same cells. Mol. Cell 81, 4736–4746.

Greasley, P.J., Bonnard, C., and Amati, B. (2000). Myc induces the nucleolin and BN51 genes: possible implications in ribosome biogenesis. Nucleic Acids Res. 28, 446–453.

Grubert, F., Srivas, R., Spacek, D.V., Kasowski, M., Ruiz-Velasco, M., Sinnott-Armstrong, N., Greenside, P., Narasimha, A., Liu, Q., Geller, B., et al. (2020). Landscape of cohesin-mediated chromatin loops in the human genome. Nature 583, 737–743.

Heinz, S., Benner, C., Spann, N., Bertolino, E., Lin, Y.C., Laslo, P., Cheng, J.X., Murre, C., Singh, H., and Glass, C.K. (2010). Simple combinations of lineage-determining transcription factors prime cis-regulatory elements required for macrophage and B cell identities. Mol. Cell 38, 576–589.

Hurlin, P.J., and Huang, J. (2006). The MAX-interacting transcription factor network. Semin. Cancer Biol. 16, 265–274.

Hurlin, P.J., Steingrímsson, E., Copeland, N.G., Jenkins, N.A., and Eisenman, R.N. (1999). Mga, a dual-specificity transcription factor that interacts with Max and contains a T-domain DNA-binding motif. EMBO J. 18, 7019–7028.

James, L., and Eisenman, R.N. (2002). Myc and Mad bHLHZ domains possess identical DNA-binding specificities but only partially overlapping functions in vivo. Proc. Natl. Acad. Sci. USA 99, 10429–10434.

Lieberman-Aiden, E., van Berkum, N.L., Williams, L., Imakaev, M., Ragoczy, T., Telling, A., Amit, I., Lajoie, B.R., Sabo, P.J., Dorschner, M.O., et al. (2009). Comprehensive mapping of long-range interactions reveals folding principles of the human genome. Science 326, 289–293.

Lin, D., Sanders, J., and Noble, W.S. (2021). HiCRep.py: fast comparison of Hi-C contact matrices in Python. Bioinformatics 37, 2996–2997.

Lin, X., Liu, Y., Liu, S., Zhu, X., Wu, L., Zhu, Y., Zhao, D., Xu, X., Chemparathy, A., Wang, H., et al. (2022). Nested epistasis enhancer networks for robust genome regulation. Science 377, 1077–1085.

Llabata, P., Mitsuishi, Y., Choi, P.S., Cai, D., Doench, J.G., Sotelo, J., Bautista, M., Esteban-Gimeno, C., Yanagida, M., Sánchez-Céspedes, M., et al. (2020). Multi-omics analysis identifies MGA as a negative regulator of the MYC pathway in lung adenocarcinoma. Mol. Cancer Res. 18, 574–584.

Martin, M. (2011). Cutadapt removes adapter sequences from high-throughput sequencing reads. EMBnet.journal 17, 10–12.

Mathsyaraja, H., Catchpole, J., Freie, B., Eastwood, E., Babaeva, E., Geuenich, M., Cheng, P.F., Ayers, J., Yu, M., Wu, N., et al. (2021). Loss of MGA repression mediated by an atypical polycomb complex promotes tumor progression and invasiveness. eLife 10, e64212.

Mumbach, M.R., Rubin, A.J., Flynn, R.A., Dai, C., Khavari, P.A., Greenleaf, W.J., and Chang, H.Y. (2016). HiChIP: efficient and sensitive analysis of protein-directed genome architecture. Nat. Methods 13, 919–922.

Nair, S.K., and Burley, S.K. (2003). X-ray structures of Myc-Max and Mad-Max recognizing DNA: molecular bases of regulation by proto-oncogenic transcription factors. Cell 112, 193–205.

Perez, A.A., Goronzy, I.N., Blanco, M.R., Yeh, B.T., Guo, J.K., Lopes, C.S., Ettlin, O., Burr, A., and Guttman, M. (2024). ChIP-DIP maps binding of hundreds of proteins to DNA simultaneously and identifies diverse gene regulatory elements. Nat. Genet. 56, 2827–2841.

Schuijers, J., Manteiga, J.C., Weintraub, A.S., Day, D.S., Zamudio, A.V., Hnisz, D., Lee, T.I., and Young, R.A. (2018). Transcriptional dysregulation of MYC reveals common enhancer-docking mechanism. Cell Rep. 23, 349–360.

Shao, P., Liu, Q., Maina, P.K., Cui, J., Bair, T.B., Li, T., Umesalma, S., Zhang, W., and Qi, H.H. (2017). Histone demethylase PHF8 promotes epithelial to mesenchymal transition and breast tumorigenesis. Nucleic Acids Res. 45, 1687–1702.

Tang, Z., Luo, O.J., Li, X., Zheng, M., Zhu, J.J., Szalaj, P., Trzaskoma, P., Magalska, A., Wlodarczyk, J., Ruszczycki, B., et al. (2015). CTCF-mediated human 3D genome architecture reveals chromatin topology for transcription. Cell 163, 1611–1627.

Yang, T., Zhang, F., Yardımcı, G.G., Song, F., Hardison, R.C., Noble, W.S., Yue, F., and Li, Q. (2017). HiCRep: assessing the reproducibility of Hi-C data using a stratum-adjusted correlation coefficient. Genome Res. 27, 1939–1949.

