## Supplementary Figures 1-4 for "Train-C: multiplexed and combinatorial profiling of transcription factor-associated chromatin contacts"

### Supplementary Figure 1. Train-C probe design, read classes, and MYC network overexpression screen

a

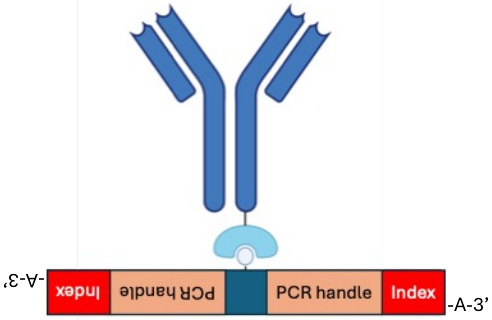


b

Outcomes m for n probes:

$m=n + {}_{n}C_{2}$

| No. of probes | Single | Double (${}_{n}C_{2}$) | Total |
| --- | --- | --- | --- |
| 1 | 1 | 0 | 1 |
| 2 | 2 | 1 | 3 |
| 3 | 3 | 3 | 6 |
| 4 | 4 | 6 | 10 |
| 5 | 5 | 10 | 15 |
| 6 | 6 | 15 | 21 |
| 7 | 7 | 21 | 28 |
| 8 | 8 | 28 | 36 |

c

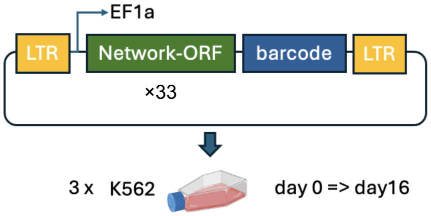


d

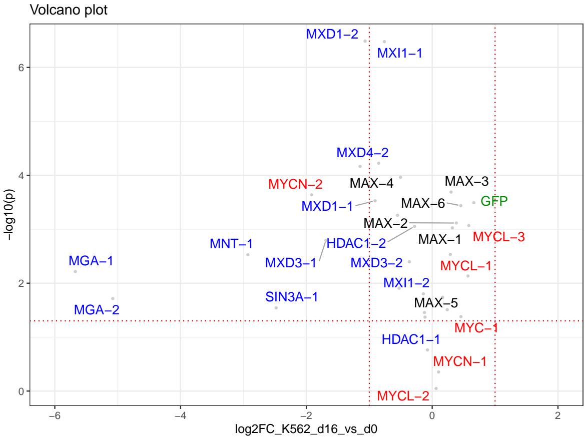


e

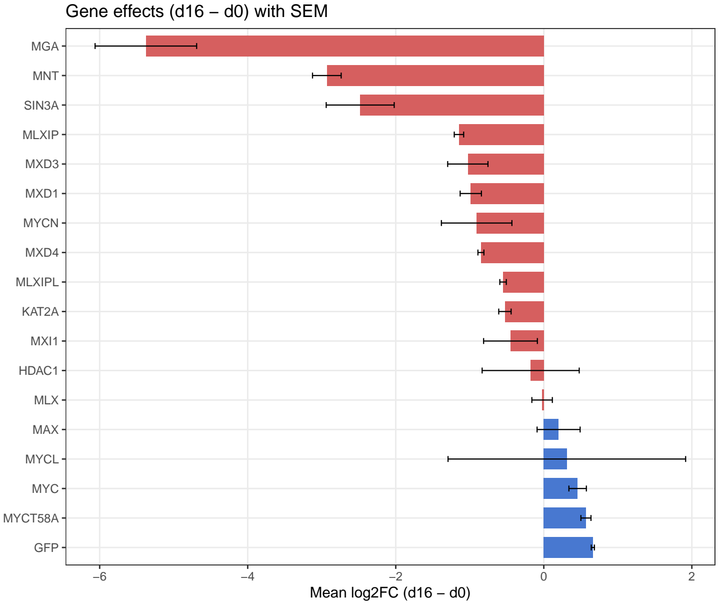

### Supplementary Figure 2. Contact map quality and known-motif enrichment at loop anchors

a

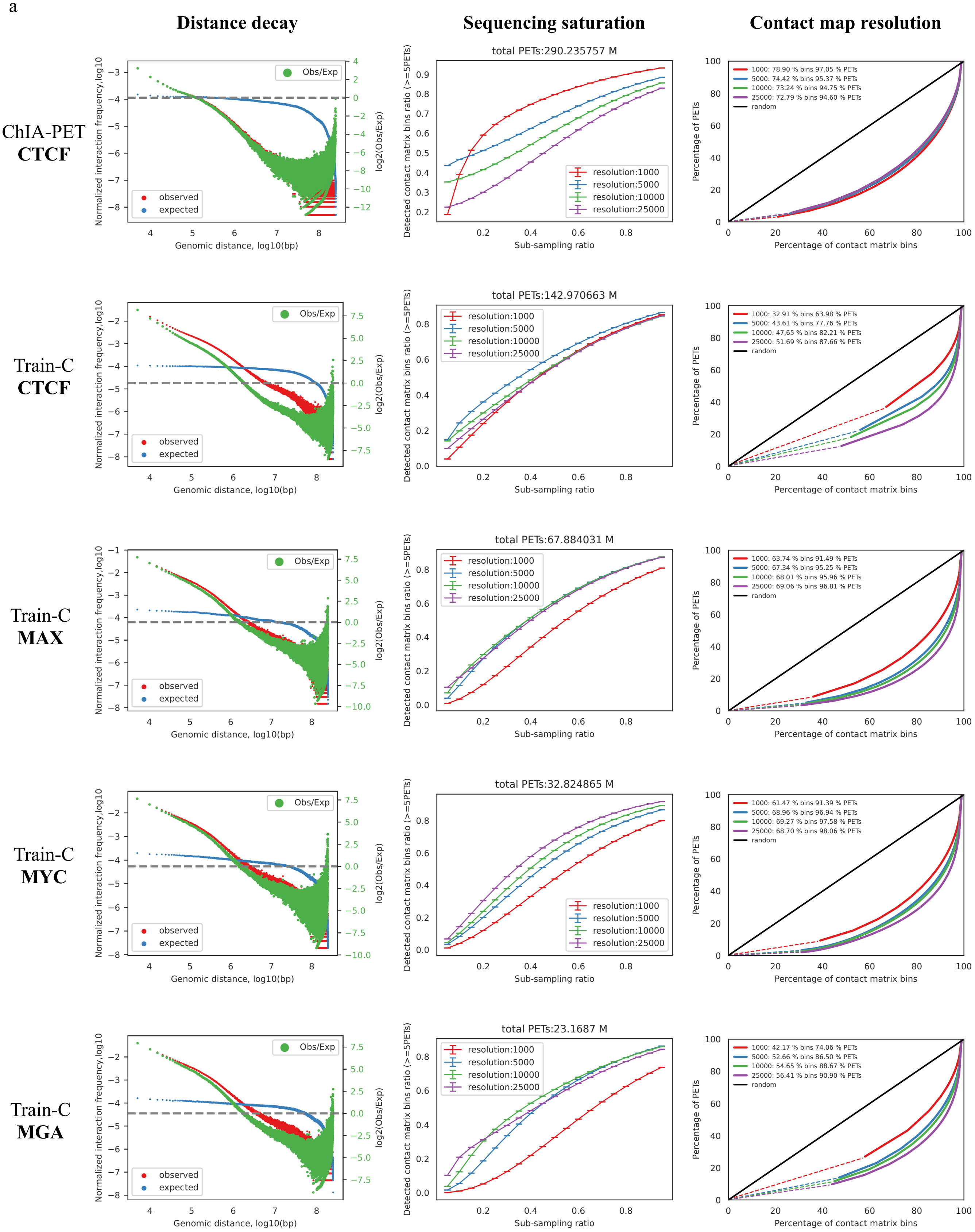

### Supplementary Figure 2 (continued)

## b

Known motif enrichment at loop anchors (top 3 per target, HOMER rank)

| | rank | motif | fold vs bg | significance | best match |
|---|---|---|---|---|---|
| **CTCF** | 1 | 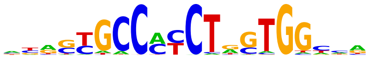 | **10.1×**<br>14.9% vs 1.5% | P = 1e-11483 | CTCF(Zf) |
| | 2 | 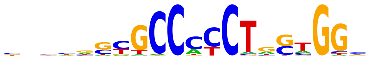 | **5.8×**<br>15.4% vs 2.7% | P = 1e-7922 | BORIS(Zf) |
| | 3 | 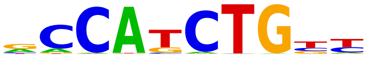 | **1.2×**<br>17.9% vs 15.1% | P = 1e-144 | NeuroD1(bHLH) |
| **MAX** | 1 | 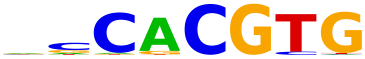 | **1.8×**<br>20.6% vs 11.2% | P = 1e-4223 | c-Myc(bHLH) |
| | 2 | 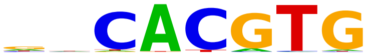 | **1.8×**<br>20.4% vs 11.3% | P = 1e-4025 | CLOCK(bHLH) |
| | 3 | 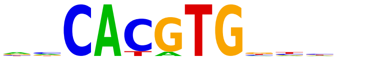 | **1.7×**<br>23.1% vs 13.7% | P = 1e-3731 | Max(bHLH) |
| **MYC** | 1 | 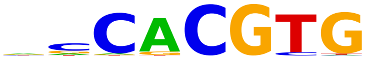 | **1.7×**<br>19.0% vs 10.9% | P = 1e-2394 | c-Myc(bHLH) |
| | 2 | 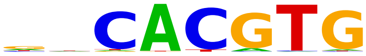 | **1.7×**<br>18.9% vs 10.9% | P = 1e-2336 | CLOCK(bHLH) |
| | 3 | 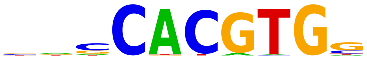 | **1.6×**<br>23.6% vs 15.0% | P = 1e-2179 | n-Myc(bHLH) |
| **MGA** | 1 | 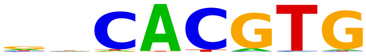 | **1.8×**<br>18.9% vs 10.4% | P = 1e-979 | CLOCK(bHLH) |
| | 2 | 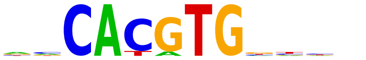 | **1.7×**<br>21.4% vs 12.4% | P = 1e-970 | Max(bHLH) |
| | 3 | 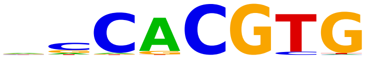 | **1.8×**<br>18.5% vs 10.2% | P = 1e-948 | c-Myc(bHLH) |

### Supplementary Figure 3. Regional proximity of MYC, MAX, and MGA ChIP-seq peaks in K562 cells

a

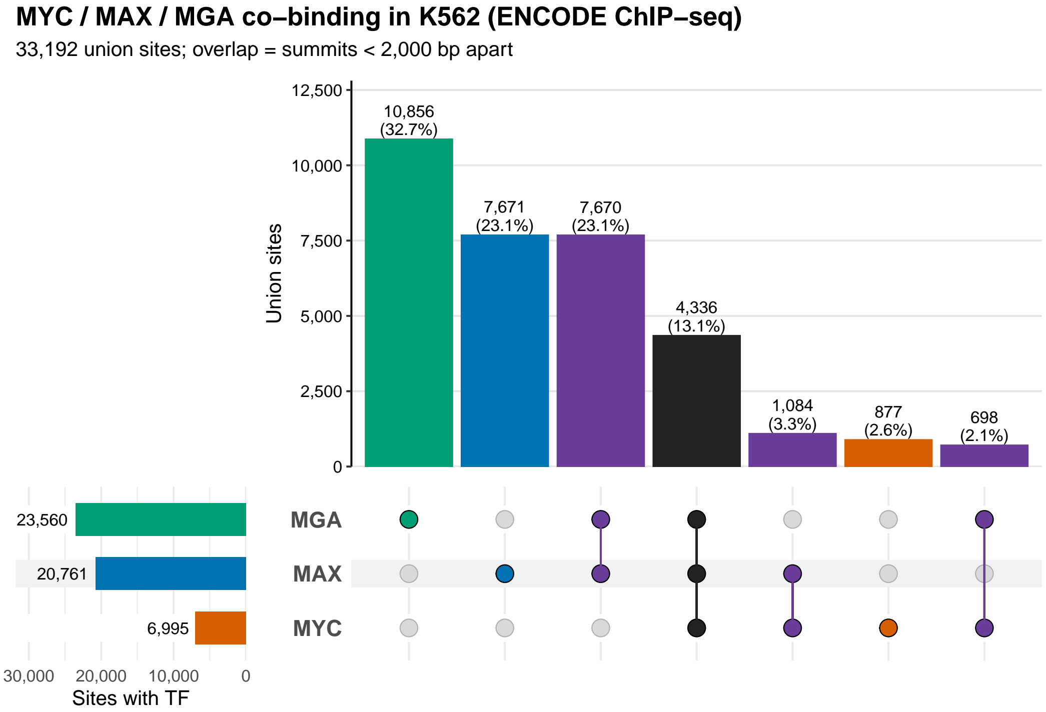


b

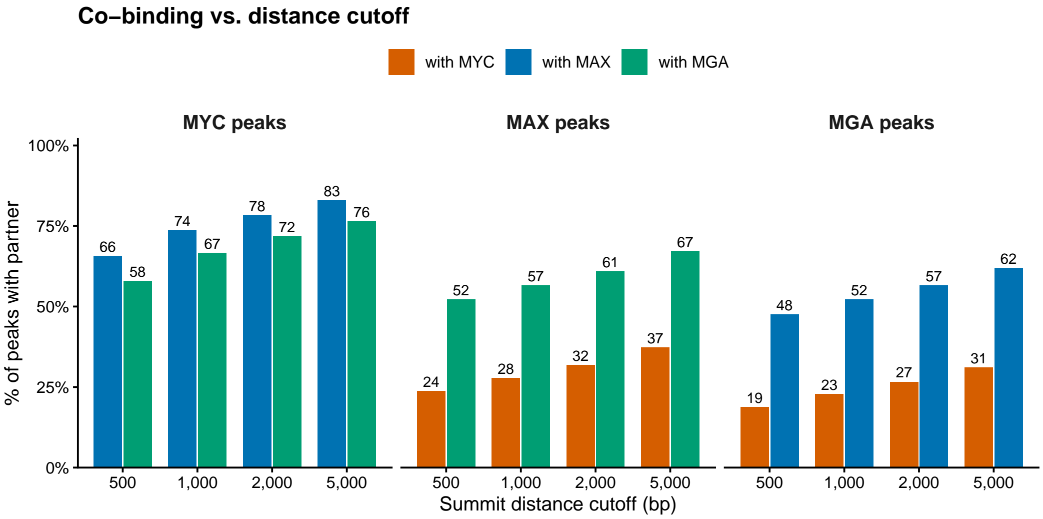

### Supplementary Figure 4. MGA alterations, inducible expression, and contact maps at the MYC locus

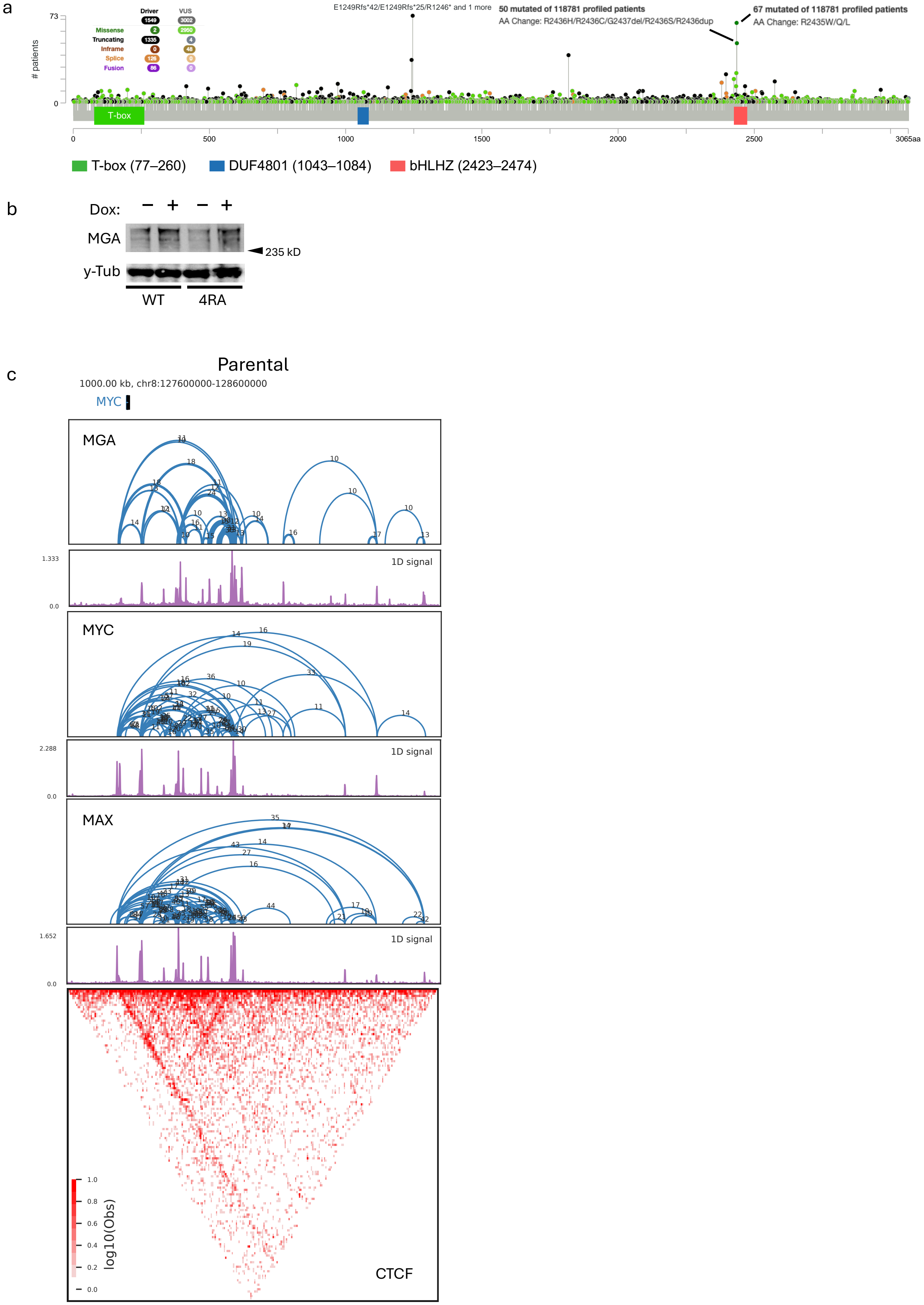

### Supplementary Figure 4 (continued)

d

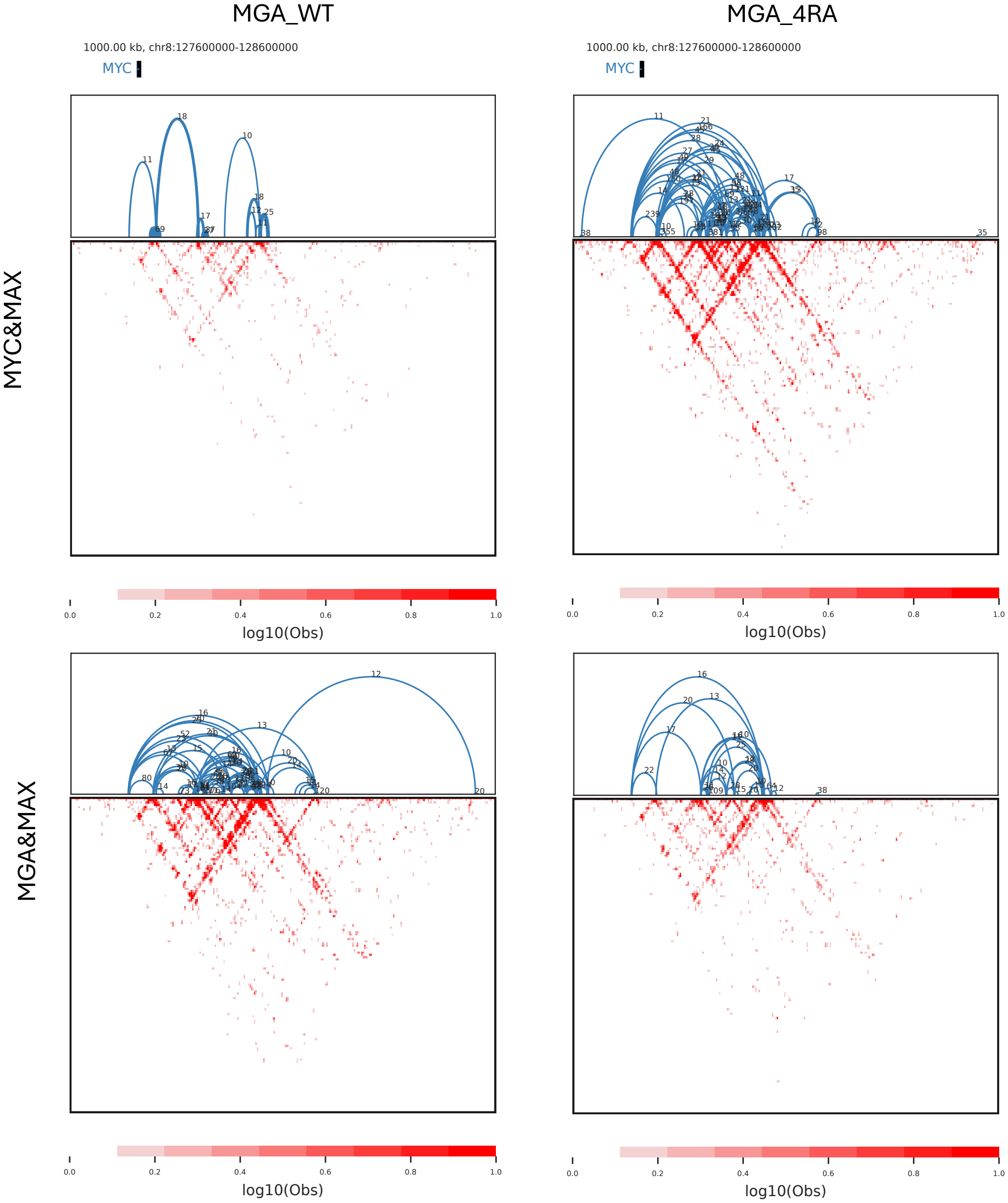
