## Supplementary Protocol 1 for "Train-C: multiplexed and combinatorial profiling of transcription factor-associated chromatin contacts"

### Supplementary Protocol 1. Train-C library preparation

This three-day protocol starts with 10 million K562 cells per reaction and uses four indexed antibody–oligonucleotide probes. We combined one to three reactions per batch. The in situ DNase I digestion was adapted from Ramani et al. (2016).

#### Day 1. Fixation and chromatin fragmentation

##### Fix the cells and isolate nuclei

**1.** Pellet the cells at 1,000 × g for 5 min. Wash twice with phosphate-buffered saline (PBS). Dilute 16% paraformaldehyde to 1% in PBS and resuspend the cells in 10 mL of this solution.

**2.** Rotate gently for 10 min at room temperature. Quench with 1 mL of 2.5 M glycine and continue gentle rotation for 10 min at room temperature.

**3.** Resuspend the cells in 10 mL of prewarmed 2 mM ethylene glycol bis(succinimidyl succinate) (EGS) in PBS. Rotate for 40 min at room temperature. Repeat the glycine quench. We included this optional second fixation in the K562 study.

**4.** Pellet the cells at 1,000 × g for 5 min and wash once with PBS. Resuspend in 1 mL of lysis buffer (10 mM Tris–HCl, pH 7.5, 10 mM NaCl, 0.2% NP-40 and 1× Roche protease inhibitors). Rotate gently for 15 min at 4 °C.

**5.** Pellet the nuclei at 1,000 × g for 5 min. Wash once by gently pipetting in the same lysis buffer. Pellet again at 1,000 × g for 5 min.

##### Permeabilize nuclei and digest chromatin

**6.** Resuspend the nuclei in 100 µL of 0.5% SDS. Incubate at 62 °C for 10 min without agitation. Add the reagents below, mix thoroughly and incubate at 37 °C for 10 min.

| Addition to the SDS-treated nuclei | Volume |
| --- | ---: |
| Water | 270 µL |
| 10% Triton X-100 | 25 µL |
| 10× DNase I buffer without $MgCl_2$ or $MnCl_2$ | 50 µL |
| 100 mM $MnCl_2$ | 50 µL |
| RNase A | 4 µL |

**Chromatin integrity (CI).** Before digestion, transfer 10 µL of the suspension to a separate tube containing 190 µL of Tris–EDTA (TE) buffer.

**7.** Add 6 U of DNase I to the remaining suspension. Mix and rotate gently for 5 min at room temperature. Add 100 µL of 6× stop solution and mix well.

**First digestion control (1st DC).** Transfer 10 µL of the stopped digest to 190 µL of TE. Retain both CI and 1st DC for proteinase K treatment on day 2.

**6× stop solution.** Combine 12.5 mL of 0.5 M EDTA and 12.5 mL of 10% (w/v) SDS. Bring to 50 mL with double-distilled water. Store at room temperature for up to 6 months.

#### Day 1 (continued). End repair, probe binding and ligation

**Train-C base buffer.** Prepare 0.1% SDS and 0.5% Triton X-100 in water.

##### Blunt the DNA ends and add 3′ A overhangs

| Component | Blunting | A-tailing |
| --- | ---: | ---: |
| Train-C base buffer | 435 µL | 430 µL |
| 10× NEBuffer 2 or 10× rCutSmart buffer | 50 µL | 50 µL |
| 10 mM dNTP mix | 5 µL | — |
| 10 mM dATP | — | 10 µL |
| Klenow DNA polymerase | 10 µL | — |
| Klenow fragment (3′→5′ $exo^{-}$) | — | 10 µL |
| **Total volume** | **500 µL** | **500 µL** |

**8.** Pellet the digested nuclei at 2,500 × g for 1 min. Resuspend in the blunting mix and rotate gently for 1 h at 37 °C. Prepare the A-tailing mix on ice during this incubation.

**9.** Pellet the nuclei at 2,500 × g for 3 min. Resuspend in the A-tailing mix and rotate gently for 1 h at 37 °C. Prepare the probe-binding mix on ice during this incubation.

##### Bind the indexed probes

| Component | Amount per reaction |
| --- | ---: |
| Train-C base buffer | 440 µL |
| 10× Dulbecco’s phosphate-buffered saline (DPBS) | 50 µL |
| 30% fetal bovine serum | 10 µL |
| CTCF, MYC, MAX and MGA probes | 1 µg per target |

The K562 panel used 1 µg per probe (range in Train-C 6.0, 1–5 µg). The probe indices were GTAT for CTCF, TTGA for MYC, CCAA for MAX and GATA for MGA.

**10.** Pellet the nuclei at 2,500 × g for 5 min. Resuspend in the probe-binding mix (approximately 500 µL). Rotate gently for 1–3 h at 4 °C and then for 30 min at room temperature.

**11.** Wash the nuclei one to three times with Train-C base buffer. Use the wash count established in pilot experiments for the antibodies in the panel.

##### Ligate the probes to chromatin in situ

**12.** Combine washed nuclei, Train-C base buffer, 5× Quick Ligation Reaction Buffer (NEB) and T4 DNA ligase (NEB, 400 U/µL) in a final volume of approximately 1,000 µL. Add the ligase last. Mix well and rotate gently for 4 h at room temperature or overnight at 16 °C.

### Day 2. Crosslink reversal and DNA circularization

#### Recover DNA from the samples and controls

**13.** Pellet the ligated nuclei at 2,500 × g for 5 min. Discard the supernatant and resuspend the nuclei by pipetting in 200 µL of PBST (PBS containing 0.1% Tween-20).

**14.** Add proteinase K to the Train-C sample and to each control as indicated below. Use a 20 mg/mL proteinase K stock and keep the samples in separate tubes.

| Sample | Starting material | Proteinase K | Elution volume |
| --- | --- | ---: | ---: |
| Train-C | Nuclei in 200 µL of PBST | 20 µL | 90–95 µL |
| CI | 200 µL of diluted control | 2 µL | 30 µL |
| 1st DC | 200 µL of diluted control | 2 µL | 30 µL |

**15.** Incubate all three tubes for 2 h at 65 °C in a thermal mixer. Alternate 30 s of shaking at 900 rpm with 4 min without shaking. Cool the tubes at room temperature for 10 min.

**16.** Purify DNA with the DNeasy Blood & Tissue Kit (QIAGEN), starting with the step that follows proteinase K treatment. Elute each sample in 10 mM Tris using the volumes above. Measure the DNA concentration with a Qubit fluorometer or NanoDrop spectrophotometer.

**First ligation control (1st LC).** Transfer 2 µL of purified Train-C DNA to 8 µL of TE. Only the Train-C sample proceeds to the second digestion.

#### Digest the purified DNA with MseI and BfaI

**17.** Add 10 U of MseI and 10 U of BfaI to each original Train-C sample. Split the digest into two reactions, each containing 5 µL of 10× rCutSmart buffer in a final volume of 50 µL. Label the two tubes as a pair.

**18.** Incubate both tubes in a thermal cycler at 37 °C for 30 min. Heat-inactivate the enzymes at 80 °C for 10 min.

**Second digestion control (2nd DC).** Transfer 2 µL of digested DNA to 8 µL of TE before circularization.

#### Circularize the digested DNA

**19.** Prepare the circularization mix for each of the two digestion tubes. Add 450 µL of mix to each digest and keep the reactions separate.

| Component | Per tube | Two tubes per sample |
| --- | ---: | ---: |
| Water | 345 µL | 690 µL |
| 5× Quick Ligation Reaction Buffer (NEB) | 100 µL | 200 µL |
| T4 DNA ligase (NEB, 400 U/µL) | 5 µL | 10 µL |
| **Total mix added** | **450 µL** | **900 µL** |

**20.** Incubate without agitation for 4 h at room temperature or overnight at 16 °C. Keep the tubes separate until column purification on day 3.

### Day 3. Purification and inverse PCR

#### Purify the circularized DNA

**21.** Heat-inactivate the ligase at 80 °C for 5 min. Cool both tubes to room temperature.

**22.** To remove residual linear DNA, add 5 µL of 10 mM ATP and 5 µL of exonuclease V to each tube. Incubate at 37 °C for 30 min, then heat-inactivate at 80 °C for 5 min. We included this optional cleanup for the K562 libraries.

**23.** Add one volume of Buffer PB (approximately 500 µL) to each tube. Load both tubes from the same sample onto a single QIAquick PCR Purification Kit column (QIAGEN) in successive aliquots. The combined volume is approximately 2 mL.

**24.** Complete the remaining purification steps according to the kit instructions. Elute the DNA in 65 µL of 10 mM Tris.

**Second ligation control (2nd LC).** Transfer 2 µL of the purified DNA to 8 µL of TE.

**25.** Quantify the circularized library with the Qubit dsDNA High Sensitivity assay. Normalize the DNA input across conditions before amplification.

#### Prepare the inverse PCR

| Component | Amount per 50 µL reaction |
| --- | ---: |
| Circularized Train-C DNA (250–500 ng) | Up to 21 µL |
| Primer 1 (10 µM) | 2 µL |
| Primer 2 (10 µM) | 2 µL |
| 2× NEBNext Ultra Q5 PCR Master Mix | 25 µL |
| Water | To 50 µL |

The two primers anneal to the PCR handles on the Train-C probes. Reserve the remaining library until the initial PCR product has passed quality control.

#### Run the thermal cycling program

**26.** Run the program below with 14 amplification cycles for the initial PCR. Use the yield and size distribution of this product to select the cycle count for the remaining library.

| Stage | Temperature | Time | Repetitions |
| --- | ---: | ---: | ---: |
| Initial annealing | 58 °C | 5 min | Once |
| Extension | 72 °C | 5 min | Once |
| Initial denaturation | 98 °C | 30 s | Once |
| Amplification | 98 °C, then 65 °C | 15 s, then 60 s | 14 cycles |
| Final extension | 65 °C | 5 min | Once |
| Hold | 13 °C | Until collection | — |

**27.** While PCR is running, equilibrate AMPure XP beads at room temperature for 30 min.

### Day 3 (continued). Library cleanup and quality control

#### Purify the PCR product with AMPure XP beads

**28.** Transfer the 50 µL PCR product to a clean 0.2 mL tube. Vortex the bead suspension until homogeneous. Add 60 µL of beads (1.2× the PCR volume) and mix by pipetting approximately 10 times without introducing bubbles.

**29.** Incubate for 5 min at room temperature. Place the tube on a magnetic rack for 2–3 min, until the solution clears. Discard the supernatant without disturbing the beads.

**30.** With the tube on the rack, wash the beads twice with 200 µL of freshly prepared 75% ethanol per wash. Remove the ethanol after each wash.

**31.** Air-dry the beads on the magnetic rack for 5–10 min. Elute the DNA in 23 µL of 10 mM Tris.

#### Assess library size and yield

**32.** Use 3 µL of purified PCR product for TapeStation analysis. Assess the fragment-size distribution and yield. The target profile is a broad distribution of fragments from 250 to 500 bp, centered near 350 bp.

**33.** Amplify the remaining library using the fewest cycles (12–16) that yield 50–500 ng of product with the target size distribution. Repeat bead cleanup and assess the product by TapeStation or Bioanalyzer.

**34.** Pool libraries that meet the size and yield criteria. Quantify the pool by Qubit before paired-end sequencing.

#### Quality-control samples

Collect each control in a separate tube at the indicated stage. Process the two day 1 controls alongside the Train-C sample during crosslink reversal and DNA purification on day 2.

| Label | Collection point | Sample | TE buffer |
| --- | --- | ---: | ---: |
| CI | Before DNase I digestion | 10 µL | 190 µL |
| 1st DC | After stopping DNase I digestion | 10 µL | 190 µL |
| 1st LC | After crosslink reversal and DNA purification | 2 µL | 8 µL |
| 2nd DC | After MseI and BfaI digestion | 2 µL | 8 µL |
| 2nd LC | After circularization and column purification | 2 µL | 8 µL |

CI denotes chromatin integrity, DC a digestion control and LC a ligation control.

#### Reference

Ramani, V., Cusanovich, D.A., Hause, R.J., Ma, W., Qiu, R., Deng, X., Blau, C.A., Disteche, C.M., Noble, W.S., Shendure, J., and Duan, Z. (2016). Mapping 3D genome architecture through in situ DNase Hi-C. Nat. Protoc. 11, 2104–2121.
